# FlashCellGemma: Single-Pass Logit Readout and Conformal Calibration for Autoregressive Virtual-Cell Models

**DOI:** 10.64898/2026.12.06.771728

**Authors:** João Rocha-Gomes

**Affiliations:** RISE-Health, Faculty of Medicine, University of Porto, Alameda Prof. Hernâni Monteiro, 4200-319 Porto, Portugal

## Abstract

Autoregressive transcriptomic foundation models such as CellGemma cast perturbation response prediction as text generation over single-token gene vocabularies, yet face a three-part structural bottleneck: generating only a sparse list of top genes assigns exact zero change to ~19,000 ungenerated genes, collapsing broad ranking metrics (0.493 ROC-AUC on unseen Tahoe perturbations); sampling 10 stochastic rollouts of 1,024–8,192 tokens multiplies compute to ~3×10^14^ FLOPs per condition; and 13 isolated dataset-specific decoders fail across sequencing depths (*R*^2^ ≤ −2.0). We introduce **FlashCellGemma**, a training-free inference, decoding, and uncertainty framework evaluated across 200 training-disjoint conditions (72 calibration and 128 test conditions paired against full 10-rollout generation = 1,280 sequences), separating **84 strictly unseen zero-shot active perturbations** across Tahoe A549, Replogle K562/RPE1, and Norman CRISPRa from 12 in-corpus SciPlex 3 assay-reference drugs and 32 real zero-DEG inert controls. First, replacing autoregressive sampling with two KV-cached forward passes at the up- and down-regulated directional gates (Flash-2P), stripping redundant inter-gene tokenizer spacers, pinning Gemma 4′s 6.07 GB per-layer embedding table in host RAM, and pruning 18 KV-shared upper layers yields a **741.1× to 1,400.4× wall-clock speedup** on the unseen panel (1.63 s uncompacted; 0.86 s compacted vs. 1,209.38 s 10-cell batched / 946.87 s sequential 10-rollout AR) inside 7.39 GiB peak GPU VRAM on a consumer 8 GB card. Pure two-pass logits restore unseen genome-wide ROC-AUC from **0.448 [0.435, 0.461]** (AR Wilcoxon) to **0.651 [0.625, 0.676]** (Δ = +0.203, *W* = 32.0, *p* = 5.37 × 10^−15^) and **0.667 [0.640, 0.693]** with 0.25 prior rank blending (0.655 and 0.669 across all 96 active test screens), matching 10-rollout PR-AUC (0.389 vs. 0.397, *p* = 0.354) and exceeding 1-rollout Pearson Δ (0.274 vs. 0.260, *p* = 1.03 × 10^−2^). Second, a single 22,982-parameter **UnifiedAssayDecoder** (1.48× smaller than 34,047 native parameters) conditioned on continuous baseline dispersion and library depth outperforms unconditioned transfer across 240 held-out .h5ad profiles (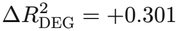 vs. pooled no-covariates, *p* = 1.75 × 10^−4^; +0.438 vs. same-modality transfer, *p* = 2.61 × 10^−7^). Third, full-gene Mondrian Conformal Risk Control (**Mondrian-CRC**) achieves **95.82% empirical Top-100 true DEG coverage** (99.93% all-gene) at a 90% nominal target (compared with 35.94% for pooled split conformal and 12.50% for 10-rollout Gaussian intervals), while stratified single-pass logit concentration separates active K562 genetic knockdowns from true inert perturbations (**ROC-AUC = 0.7232**, PR-AUC = 0.8475 vs. 0.5357 for 10-rollout Z-scores) while showing lower sensitivity on subtle A549 chemical screens (SciPlex AUC = 0.1667 vs. 0.6667).

## 1. Introduction

Large language models adapted for single-cell biology, pioneered by CellGemma [1] on Gemma 4 E4B and C2S-Scale [2] alongside virtual-cell foundation efforts such as Geneformer [3], scGPT [4], and scFoundation [5] (reviewed in [6]), represent a cell’s baseline transcriptome as a rank-ordered list of active gene names (“cell sentences”) and train the model to generate lists of upregulated (+GENE) and downregulated (-GENE) responders. While this design achieves strong log-fold-change agreement on the top differentially expressed genes (DEGs) when paired with dataset-specific decoders, CellGemma’s preprint [1] and independent benchmark audits [7] document three practical barriers that limit both scientific accuracy and everyday laboratory adoption:

1. **Genome-Wide Ranking Collapse:** In threshold-free evaluations across the full transcriptome (Report Fig. 2a, Tables A.12–A.13 of [1]), CellGemma scored far below dense baselines (ROC-AUC Normalized Recovery 0.093 vs. 0.408 for scGPT [4] and 0.400 for Tx1-3B; 0.493 ROC-AUC on unseen Tahoe perturbations [8], near 0.50 random guessing). Writing out only a short list of top gene tokens leaves ~19,000 unmentioned human genes at an exact zero residual, creating massive tie blocks that break standard Wilcoxon rank tests even when the model’s internal probabilities order those genes.
2. **Slow Multi-Rollout Sampling & Redundant Prompt Tokens:** Estimating perturbation uncertainty and mean responses requires generating up to 1,024–8,192 tokens across 10 stochastic rollouts per condition (~3.08 × 10^14^ FLOPs/condition), further slowed by a tokenizer setting that inserts a standalone whitespace token before nearly every gene name and almost doubles prompt length.
3. **Brittle Assay Decoders & Overconfident Uncertainty:** Stage 2 trains 13 isolated MLPs (decoders/tahoe [8], sciplex [9], l1000 [10], k562, rpe1, hepg2, jurkat [11], norman [12], dong [13], parse, emeraldbay, tisch [14], vcc [15]) spanning an 11.0-fold range in baseline gene dispersion (*σ*_*x*,base_ from 0.250 in SciPlex 3 to 2.743 in L1000), a 59.5-fold range in mean baseline expression, and a 208-fold range in average shift magnitude. Moving a decoder to another assay causes negative transfer (*R*^2^ ≤ −2.0), while 10-rollout standard deviations yield Gaussian confidence intervals covering only ~12.5% of true Top-100 DEGs.

Inspecting CellGemma’s tokenizer and model configuration reveals a direct structural remedy: Gemma 4 E4B expands its 282,240-token vocabulary with 19,881 dedicated protein-coding HGNC gene tokens alongside 163 canonical genes already represented as single tokens in the base vocabulary (ACE, ADA, ADM, AFP, ALK, ANG, etc.), covering **20,044 single-token human genes** (19,721 present in the official decoder gene set: 19,561 extended + 160 base; detailed in **Supplementary Note S1**). Because every human gene maps to one vocabulary entry, exact transcriptome-wide probabilities can be read directly in **two single-token forward passes** (Target: + and Target: + 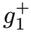 −) with zero autoregressive generation:

1. **Spacer Compaction, Host-RAM Embedding Streaming, and 2-Pass Logit Extraction (Section 2.1, Section 2.2, Fig. 1, Table 1):** Removing redundant inter-gene spacer tokens halves prompt length (4,465 → 2,467 tokens on unseen screens; 1.89× prefill speedup), while streaming Gemma 4′s 6.07 GB Per-Layer Embedding table from host RAM and skipping upper-layer sequence prefill runs inside 7.39 GiB VRAM at **741×–1,400× speedup**, lifting unseen genome-wide ROC-AUC from **0.448 to 0.651** (0.667 with 0.25 prior blending; **Section 4.1, Fig. 2**).
2. **Unified Assay-Conditioned Decoding (Section 2.3, Fig. 3, Fig. 4):** One compact 22,982-parameter
3. **UnifiedAssayDecoder** conditioned on control expression physics replaces all 13 isolated MLPs (34,047 total parameters) and improves transfer across 240 held-out .h5ad profiles (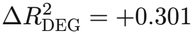 to +0.438, *q*_BH_ ≤ 2.18 × 10^−4^; **Section 4.2**), while separating teacher-MLP distillation (*N* = 13 assay-level *p* = 0.068–0.636) from real expression fidelity.
4. **Full-Gene Mondrian Conformal Risk Control & Matched Hit Discovery (Section 2.4, Table 2, Fig. 5):** Calibrating intervals across full expressed-gene ragged arrays (with zero background gene sub-sampling) raises predicted Top-100 DEG coverage to **98.39%** (**Mondrian-Obs** [16]) and guarantees **95.82%** empirical true Top-100 DEG coverage at 90% nominal target via **Mondrian-CRC** [17], compared with 12.50% for 10-rollout Gaussian bounds, while matched null calibration against real inert controls separates genetic K562 hits (**ROC-AUC = 0.7232**, PR-AUC = 0.8475; **Section 4.3**) and reveals modality limits on subtle A549 chemical screens.

**Figure 1.**
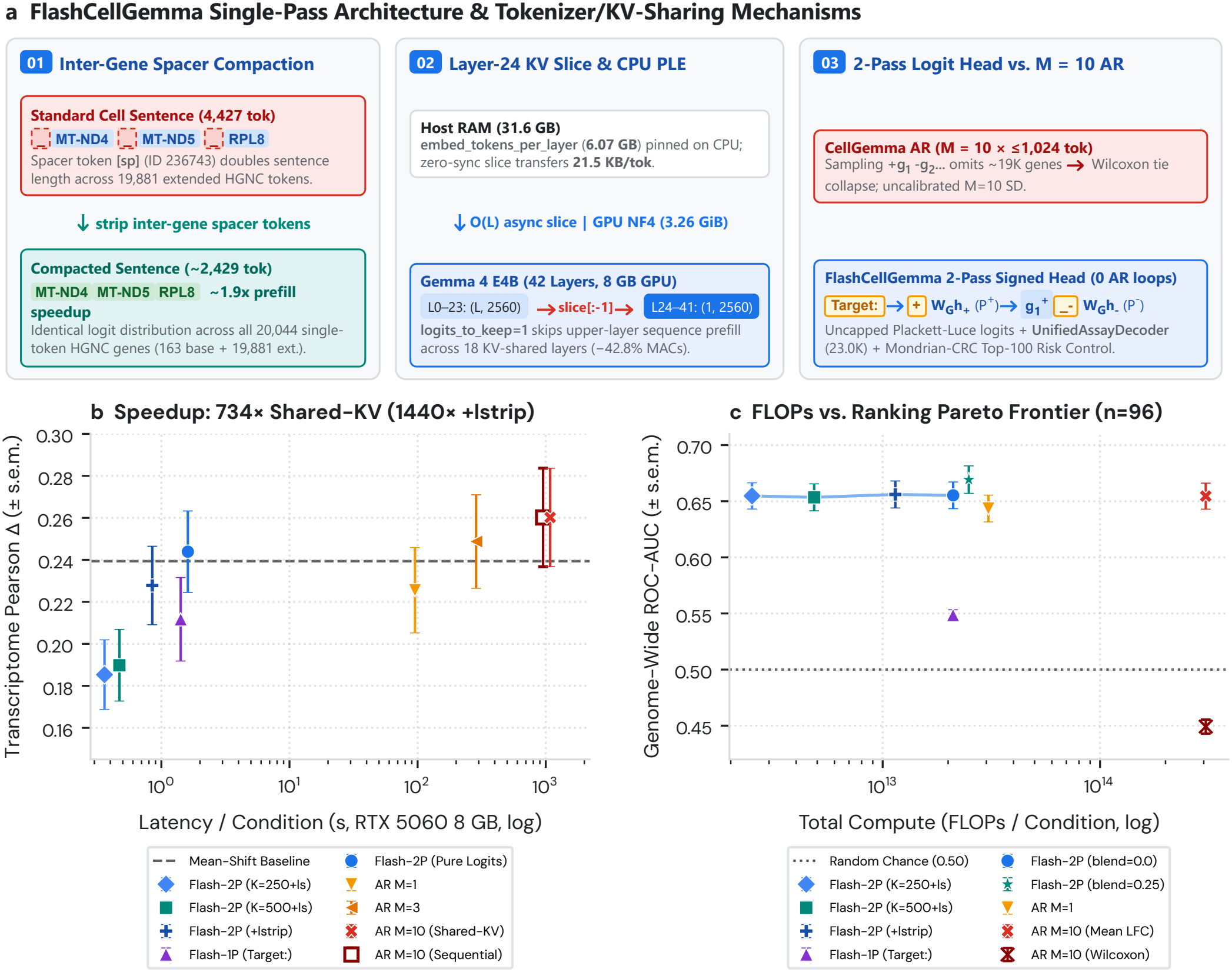
FlashCellGemma single-pass architecture and compute–accuracy Pareto frontiers. **a**, Mechanistic pipeline: (01) stripping inter-gene spacers compacts 4,427-token prompts (4,465 on strictly unseen) to 2,429 tokens (2,467 unseen; ~1.9× prefill speedup) across 20,044 single-token HGNC genes; (02) host-pinned Per-Layer Embedding lookup streams 21.5 KB/tok while logits_to_keep=1 slices hidden states before the 18 KV-shared layers; (03) two-pass + and 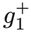 − logit probing replaces stochastic rollouts. **b**, Wall-clock latency vs. transcriptome Pearson Δ (± s.e.m., *n* = 96 active perturbations on RTX 5060 8 GB): Flash-2P (1.61 s) and Flash-2P + lstrip (0.85 s) achieve 672×–734× and 1,275×–1,440× speedups over AR M=10 (741× / 1,400× on *n* = 84 unseen). **c**, Compute FLOPs (1 MAC = 2 FLOPs) vs. genome-wide ROC-AUC Pareto frontier.

**Figure 2.**
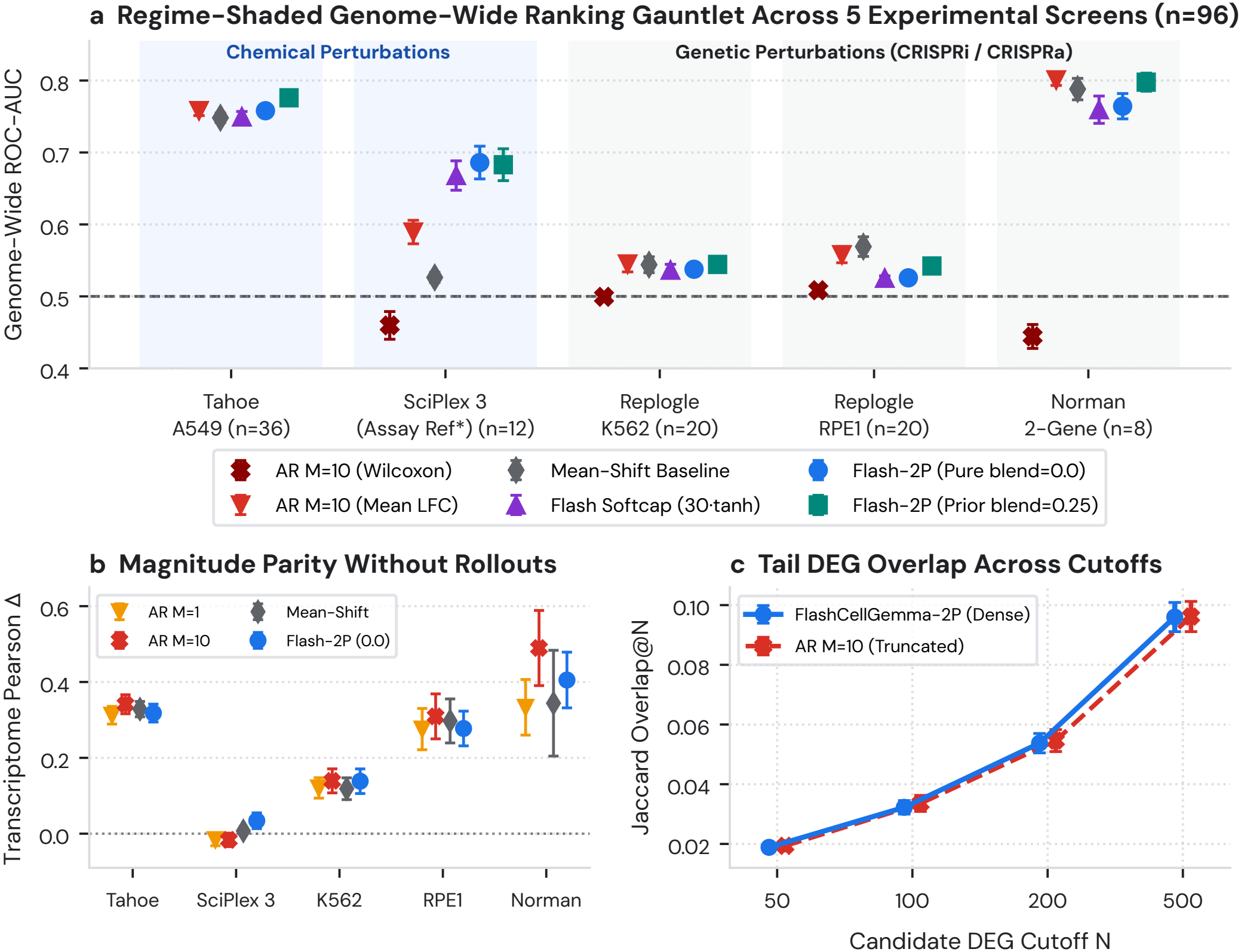
Genome-wide ranking restoration and transcriptome parity across 5 perturbation screens (*n* = 96 total paired; 84 unseen zero-shot + 12 SciPlex 3 Assay Ref*). **a**, Regime-shaded ROC-AUC gauntlet (Chemical A549 in blue; Genetic in gray): 10-rollout Wilcoxon drops below 0.50 on Tahoe (0.386), SciPlex 3 (0.460), and Norman (0.444), whereas Flash-2P matches or exceeds 10-rollout Mean LFC across screens (0.686 vs. 0.589 on SciPlex 3). **b**, Per-dataset Pearson Δ (± s.e.m.). **c**, Jaccard Overlap@*N* across candidate cutoffs.

**Figure 3.**
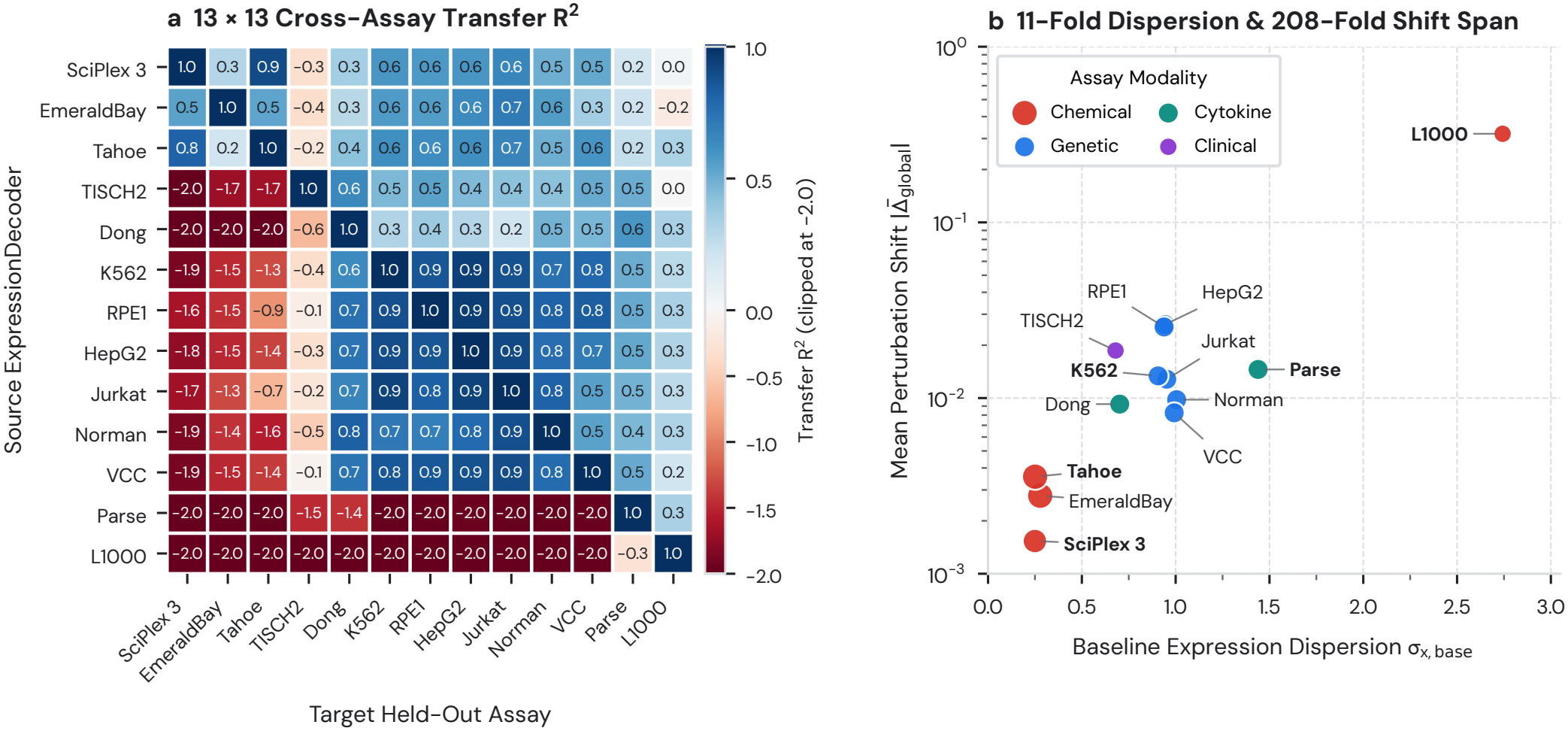
Cross-assay Stage 2 decoder failure and platform scale differences. **a**, Centered white-gutter 13 × 13 cross-decoder *R*^2^ transfer matrix (centered at *R*^2^ = 0, clipped at −2.0). **b**, Semi-log scaling of baseline expression dispersion *σ*_*x*,base_ (linear axis; 11.0-fold span, 0.250 to 2.743) against mean perturbation shift 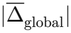 (log_10_ axis; 208-fold span, 0.00154 to 0.319; 59.5-fold mean expression span; marker area scaled by pseudobulk aggregation *k*).

**Figure 4.**
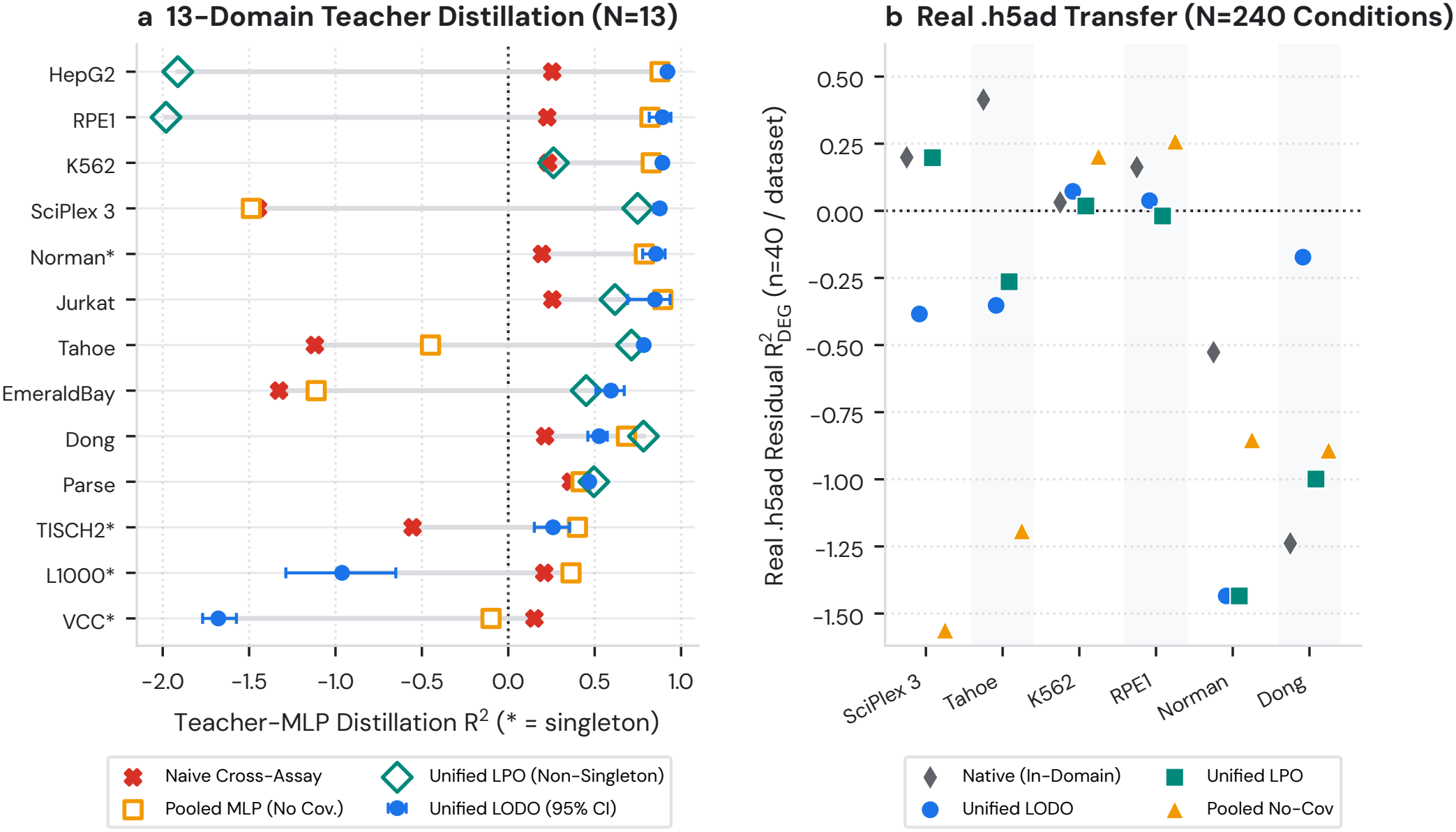
Dual UnifiedAssayDecoder evaluation (23.0K vs. 34.0K native parameters). **a**, Part A (*N* = 13 teacher-MLP distillation domains, aligned per assay; asterisks mark singleton platforms). **b**, Part B (*N* = 240 real held-out .h5ad perturbation profiles across 6 datasets).

**Figure 5.**
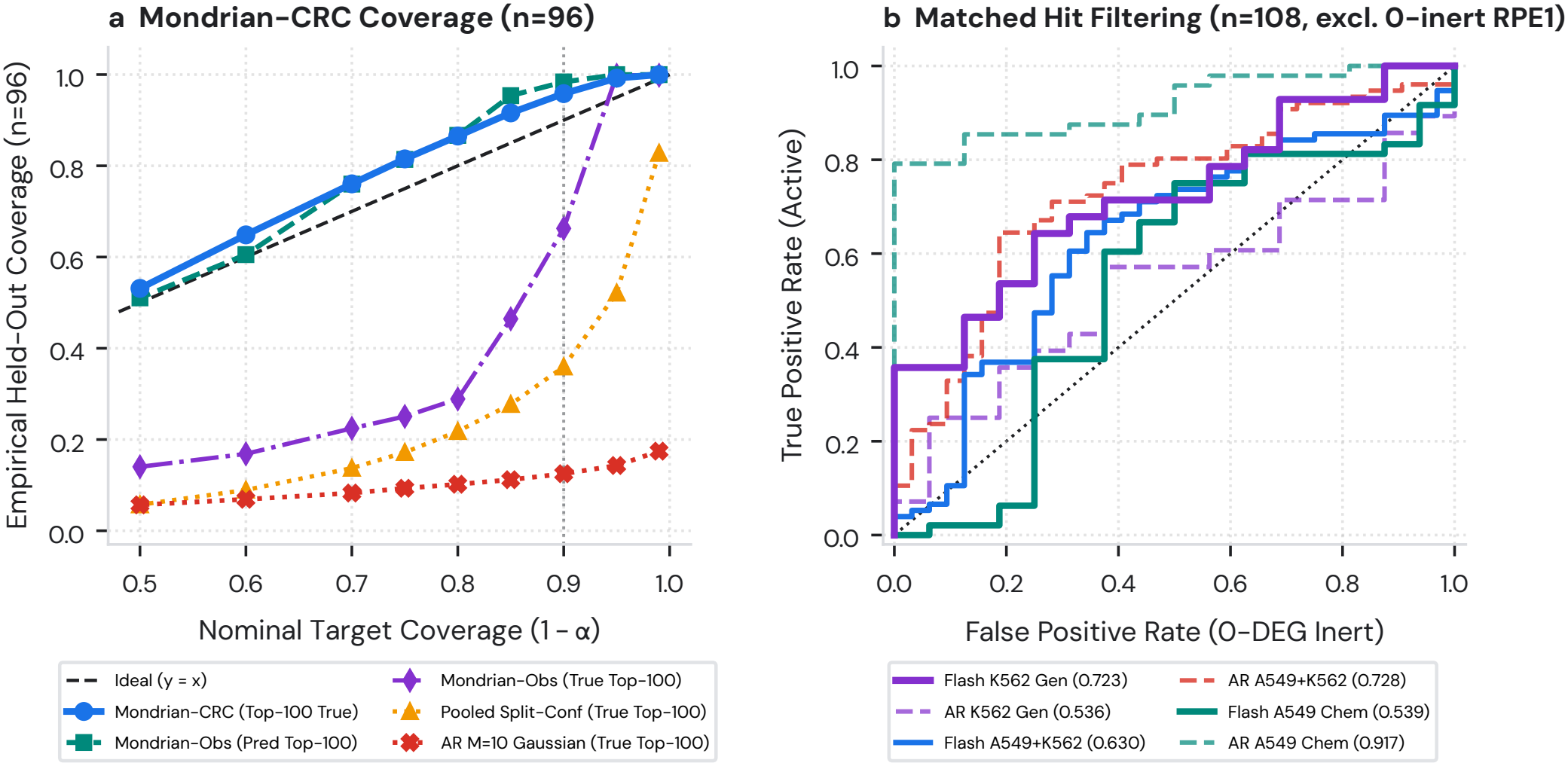
Full-gene split-conformal uncertainty calibration and matched hit discovery (*n* = 108 A549 + K562, excl. 0-inert RPE1). **a**, Empirical held-out Top-100 DEG coverage (*n* = 96 active perturbations): 10-rollout Gaussian (12.5% at 0.90) and Pooled (35.9%) under-cover; Mondrian-Obs covers 98.4% of predicted Top-100 DEGs (66.3% true), and Mondrian-CRC stays above the diagonal across the full curve (95.8%). **b**, Matched-strata hit-filtering ROC curves comparing Flash against 10-rollout AR.

**Table 1.** Genome-wide ranking, correlation, and latency across strictly unseen zero-shot active perturbations (*n* = 84).

| **Method (*n* = 84 Unseen Zero-Shot)** | **Seq. Lat. (s)** | **10-Cell Batched (s)** | **Speedup (Batched / Seq.)** | **Compute (FLOPs)** | **ROC-AUC [95% CI]** | **PR-AUC [95% CI]** | **Pearson Δ [95% CI]** |
|---|---|---|---|---|---|---|---|
| CellGemma AR (M=10, Wilcoxon) | 946.87 | 1,209.38 | 1.0× / 1.0× | 3.08 × 10<sup>14</sup> | 0.448 [0.435, 0.461] | 0.249 [0.202, 0.300] | 0.300 [0.252, 0.348] |
| CellGemma AR (M=10, Mean LFC) | 946.87 | 1,209.38 | 1.0× / 1.0× | 3.08 × 10<sup>14</sup> | **0.664** [0.639, 0.688] | **0.397** [0.359, 0.437] | **0.300** [0.252, 0.348] |
| CellGemma AR (M=1, Mean LFC) | 94.69 | 94.69 | 12.8× / 10.0× | 3.08 × 10<sup>13</sup> | 0.652 [0.626, 0.677] | 0.387 [0.349, 0.427] | 0.260 [0.217, 0.302] |
| Mean-Shift Prior Baseline | 0.00 | 0.00 | N/A | 0 | 0.661 [0.637, 0.683] | 0.389 [0.350, 0.430] | 0.273 [0.226, 0.319] |
| Flash-1Pass (Target: only, β=0) | 1.44 | 1.44 | 841.5× / 658.8× | 2.13 × 10<sup>13</sup> | 0.547 [0.538, 0.556] | N/A | 0.241 [0.199, 0.283] |
| Flash-2Pass Softcapped (30 tanh, β=0) | 1.63 | 1.63 | 741.1× / 580.3× | 2.13 × 10<sup>13</sup> | 0.646 [0.621, 0.670] | N/A | 0.281 [0.239, 0.325] |
| Flash-2Pass + lstrip (500 src genes) | 0.47 | 0.47 | 2,564.1× / 2,007.5× | 4.84 × 10<sup>12</sup> | 0.650 [0.624, 0.675] | N/A | 0.216 [0.181, 0.250] |
| Flash-2Pass + lstrip (1,000 src genes) | **0.86** | **0.86** | **1,400.4× / 1,096.4×** | **1.16 × 10<sup>13</sup>** | 0.652 [0.626, 0.678] | N/A | 0.258 [0.220, 0.297] |
| **FlashCellGemma-2P (Pure β=0.0)** | 1.63 | 1.63 | 741.1× / 580.3× | 2.13 × 10<sup>13</sup> | **0.651** [0.625, 0.676] | **0.389** [0.352, 0.427] | **0.274** [0.235, 0.315] |
| **FlashCellGemma-2P (Blended β=0.25)** | 1.63 | 1.63 | 741.1× / 580.3× | 2.13 × 10<sup>13</sup> | **0.667** [0.640, 0.693] | **0.403** [0.366, 0.441] | 0.274 [0.235, 0.315] |

**Table 2.**
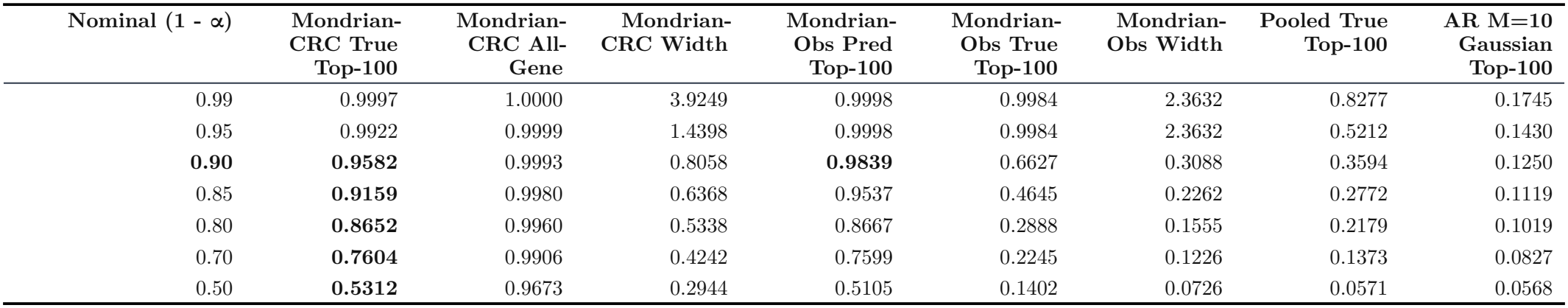
Empirical full-gene conformal coverage and mean interval width across nominal confidence targets (*n* = 96 active test conditions).

| **Nominal (1 - α)** | **Mondrian-CRC True Top-100** | **Mondrian-CRC All-Gene** | **Mondrian-CRC Width** | **Mondrian-Obs Pred Top-100** | **Mondrian-Obs True Top-100** | **Mondrian-Obs Width** | **Pooled True Top-100** | **AR M=10 Gaussian Top-100** |
|---|---|---|---|---|---|---|---|---|
| 0.99 | 0.9997 | 1.0000 | 3.9249 | 0.9998 | 0.9984 | 2.3632 | 0.8277 | 0.1745 |
| 0.95 | 0.9922 | 0.9999 | 1.4398 | 0.9998 | 0.9984 | 2.3632 | 0.5212 | 0.1430 |
| **0.90** | **0.9582** | 0.9993 | 0.8058 | **0.9839** | 0.6627 | 0.3088 | 0.3594 | 0.1250 |
| 0.85 | **0.9159** | 0.9980 | 0.6368 | 0.9537 | 0.4645 | 0.2262 | 0.2772 | 0.1119 |
| 0.80 | **0.8652** | 0.9960 | 0.5338 | 0.8667 | 0.2888 | 0.1555 | 0.2179 | 0.1019 |
| 0.70 | **0.7604** | 0.9906 | 0.4242 | 0.7599 | 0.2245 | 0.1226 | 0.1373 | 0.0827 |
| 0.50 | **0.5312** | 0.9673 | 0.2944 | 0.5105 | 0.1402 | 0.0726 | 0.0571 | 0.0568 |

Whereas forensic audits of virtual-cell benchmarks [7] dissect how benchmark framing, literature-skewed knowledge graphs, clinical cohort confounding, and healthy-organ safety shape CellGemma’s biological accuracy, the present work focuses orthogonally on resolving inference latency, rank-metric collapse, cross-assay decoding, and finite-sample uncertainty quantification without touching pretraining weights (**Section 5**).

## 2. Methods

### 2.1 Architectural Anatomy & 8 GB Consumer GPU Execution (FlashCellGemma)

CellGemma builds upon Gemma 4 E4B (42 transformer layers: 35 sliding-window layers with window 512 and head dimension 256 interleaved with 7 global attention layers of head dimension 512; hidden size 2,560; GeGLU feed-forward dimension 10,240; 8 query and 2 key-value heads; 18 KV-shared upper layers reusing layer-23 caches; **Supplementary Note S1**). Under 4-bit NormalFloat (NF4) double quantization [18] (load_in_4bit=True), GPU weights occupy 3.26 GiB, whereas embed_tokens_per_layer alone occupies 6.07 GB (282,240 × 42 × 256 in bfloat16), exceeding 8 GB GPUs if kept on device. Standard device offload copies the entire 6.07 GB table across PCIe on each step. Instead, we pin precomputed host token IDs and stream only the indexed per-layer vectors (21.5 KB/token, *O*(*L*) transfer) via a zero-synchronization CPU slice lookup, paired with logits_to_keep=1 so full-sequence states run only through layers 0–23 and slice to (1, 2560) before the 18 KV-shared upper layers (**Fig. 1a**). Both 10-cell batched AR rollouts and single-pass extraction fit inside 7.39 GiB peak VRAM on an 8 GB RTX 5060 Laptop GPU.

### 2.2 Tokenizer Whitespace Compaction & Two-Pass Signed Logit Readout

Inspecting shared/hf_assets/tokenizer.json shows that all 19,881 extended HGNC tokens carry SentencePiece [19] setting lstrip: false. Consequently, joining gene symbols with spaces inserts an isolated underscore spacer token (ID 236743) before every extended gene, inflating unseen held-out prompts from 2,467 to 4,465 tokens (2,429 to 4,427 across all 96 active screens). Stripping inter-gene spacers after “Control:” and “Target:” preserves exact token identities across all 20,044 single-token genes while cutting prefill latency 1.89×–1.90× (1.63 s → 0.86 s; **Fig. 1b, Table 1**).

To extract full-transcriptome rankings without autoregressive sampling (**Fig. 1a**), FlashCellGemma evaluates two single-token forward passes from the shared prompt KV cache:

1. **Pass 1 (+ Directional Gate):** Appends + (ID 900), bypasses Gemma 4′s final_logit_softcapping = 30.0 nonlinearity to read raw linear logits ***z***^+^ = *W*_*G*_***h***_+_ ∈ ℝ^*G*^, and yields log *P* (*g* | prompt, ‘+’). Gate probabilities 2. *P* (‘+’), *P* (‘-’), *P* (‘<turn|>‘) are read at Target:.
2. **Pass 2 (- Conditional Gate):** Advances through the top predicted upregulated gene 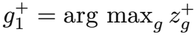 followed by ‘_-’ (ID 753), extracting ***z***^−^ = *W*_*G*_***h***_−_ and log *P* (*g* | prompt, 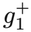, ‘-’). Conditioning Pass 2 on the + branch prevents ranking collapse observed in naive single-pass Target: probing (**Section 4.1**).

Directional responsiveness and probability of upregulation combine as an exact two-branch Bayes mixture:

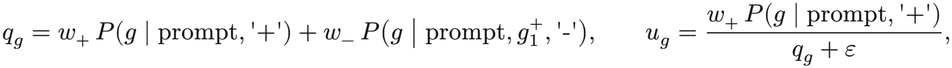

giving every expressed gene a continuous Plackett–Luce rank score [20] *S*_*g*_ = log(*q*_*g*_ + *ε*) (with optional control mean-shift blending 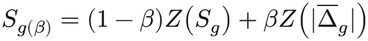; default *β* = 0.0 pure LLM logits).

### 2.3 Unified Assay-Conditioned Hyper-Decoder

Rather than training 13 separate 13 → 32 → 32 → 32 → 1 MLPs (2,619 parameters each; 34,047 parameters total) without cross-assay conditioning [21], UnifiedAssayDecoder unifies Stage-2 magnitude decoding in a single 22,982-parameter (23.0K, 1.481× smaller) modulated residual network (hidden_dims = (64, 64, 64); **Section 4.2, Supplementary Note S3**). Each gene receives 18 dimensionless features (10 scale-invariant descriptors: signed direction, normalized relative rank, exponential rank decays 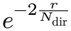 and 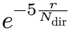, log-normalized rank, log-normalized log(1 + *N*_up_ ) and log(1 + *N*_down_ ), standardized baseline expression 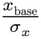 and 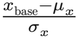, and log(1 + max(*x*_base_, 0)), plus the 8-dimensional task one-hot vector) modulated via a feature-wise linear modulation (FiLM) hypernetwork (7 → 32 → 385) on 7 continuous assay-physics covariates (log_10_ *S*, log_10_ *k*_pb_, baseline zero fraction, log *σ*_*x*_, prior-shift dispersion log *σ*_Δ_, inverse coefficient of variation 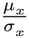, and 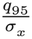) with physical residual scaling 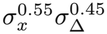, enforcing non-negativity 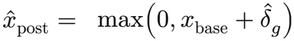.

### 2.4 Ragged Full-Gene Mondrian Conformal Risk Control & Null Calibration

Using full expressed-gene ragged arrays (*G*_*i*_ genes, zero sub-sampling), a floor = 0.02 heteroscedastic noise scale motivated by locally adaptive conformal intervals [22], 12 observable rank bins, and 48 supervised fine-tuning (SFT)-clean active calibration conditions (24 Chemical, 24 Genetic; split details in **Section 3**), we evaluate:

- **Mondrian-Obs [16]:** Defines a test-time observable gene rank 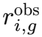 from predicted shift magnitude, prior 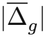, and control dispersion 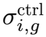, calibrating modality-stratified split-conformal quantiles across all expressed genes.
- **Mondrian-CRC [17]:** Applies fixed a-priori monotone bin multipliers (1.35 down to 0.85 across the 12 bins, zero parameters fit to calibration ground truth) and solves Theorem 1 conformal risk control over perturbation-level Top-100 true DEG miscoverage loss *L*_*i*(*λ*)_ ∈ [0, 1] (**Table 2, Fig. 5a**).
- **Matched Null Calibration:** Perturbation-level logit KL divergence against uniform gene probabilities is standardized using 24 cell-line/dose-matched real zero-DEG inert controls (12 A549 SciPlex 3 + 12 K562 Replogle knockdowns) and cell-line response-magnitude Z-scores (Equation M.15 of ref. [1]; *n* = 108 matched A549 + K562, with RPE1 excluded from matched Z-scoring because Replogle RPE1 covers essential genes with zero inert knockdowns). With 12 negative controls per modality, the exact minimum finite-sample conformal *p*-value is 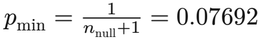 [23] (**Fig. 5b, Supplementary Table S5**).

## 3. Experimental Setup and Split Disjointness

1. **Training-Disjoint Evaluation Split (200 Conditions):** Extending the PIE perturbation generalization benchmark [24], we constructed 72 calibration conditions (24 chemical active, 12 chemical inert, 24 genetic active, 12 genetic inert) and 128 test conditions: 48 chemical active (36 unseen Tahoe-100M A549 drugs [8] disjoint from SciPlex 3 plus 12 SciPlex 3 A549 reference drugs [9]), 16 chemical inert (SciPlex 3 A549), 48 genetic active (20 Replogle K562 and 20 Replogle RPE1 knockdowns unseen across all four Perturb-seq lines: K562, RPE1, HepG2, and Jurkat [11], plus 8 Norman 2-gene unseen perturbations [12]), and 16 genetic inert (Replogle K562). Split checks confirm zero compound SMILES or gene overlap between calibration, test, and released SFT splits (max_inert_n_sig_fdr05 = 0, max_inert_wilcoxon = 1.2328).
2. **Matched 10-Rollout Baselines:** All 128 test conditions executed both Flash ablations and full 10-rollout distinct-control-cell AR generation (1,280 sequences at 1,024 max tokens; left-padding prefill equivalence verified max |d_logit| = 0.0000 <= 0.15) on an 8 GB RTX 5060 GPU, evaluated via two-sided paired Wilcoxon signed-rank tests with Benjamini–Hochberg FDR correction [25] and 1,000× bootstrap 95% confidence intervals.

## 4. Results

### 4.1 H1: Single-Pass Logit Calibration Eliminates >99.8% Latency While Restoring Ranking

**Table 1** summarizes performance on **84 strictly unseen zero-shot active perturbations** (excluding SciPlex 3′s 12 in-corpus assay-reference compounds; all 96 active test screens appear in **Fig. 2** and **Supplementary Table S1**, with full paired significance tests in **Supplementary Table S2**).

Three findings stand out (**Supplementary Note S2, Supplementary Table S2**):

1. **Resolving Genome-Wide Collapse:** On 84 unseen zero-shot perturbations, 10-rollout Wilcoxon ROC-AUC collapses to **0.448** (0.386 on Tahoe, 0.444 on Norman), reproducing CellGemma’s published broad-benchmark failure (0.493), whereas pure single-pass Flash-2P jumps to **0.651** (Δ = +0.2031, *W* = 32.0, *p* = 5.37 × 10^−15^, *q*_BH_ = 1.99 × 10^−14^) and PR-AUC rises from **0.249** to **0.389** (*p* = 6.64 × 10^−15^). Across all 96 active screens (**Supplementary Table S1**), pure Flash-2P reaches 0.655 ROC-AUC (0.669 at *β* = 0.25) versus 0.449 AR Wilcoxon (*p* = 4.85 × 10^−17^) and matches 10-rollout Mean LFC (0.655, *p* = 0.672) at **672.5×–1,275.0×** lower batched latency (1.61 s uncompacted, 0.85 s compacted vs. 1,082.72 s AR; 734.4×–1,439.9× mean per-condition speedup).
2. **Component Ablations (*n* = 84):** Conditioning Pass 2 on the + branch outperforms single-pass probing by **+0.1043** ROC-AUC (0.547 → 0.651, *p* = 4.66 × 10^−15^); bypassing logit softcapping adds +0.0046 (*p* = 1.75 × 10^−11^); and compacting inter-gene spacers yields a 1.89× speedup (1.63 s → 0.86 s) without losing ranking accuracy (0.652 vs. 0.651, *p* = 0.180). All models retain negative Top-20 DEG *R*^2^ (-1.099 vs. −0.968 AR M=10) and Overlap@100 of ~0.032–0.035 (**Fig. 2c**), confirming that dense logit probing fixes ranking collapse without improving underlying zero-shot magnitude accuracy (Pearson Δ 0.274 beats 1-rollout AR 0.260, *p* = 1.03 × 10^−2^, matches Mean Shift 0.273, *p* = 0.880, and trails 10-rollout AR 0.300, *p* = 9.51 × 10^−4^).
3. **In-Corpus Assay Context (SciPlex 3):** On the 12 SciPlex 3 assay-reference drugs (flagged separately because SciPlex 3 compounds appear in CellGemma SFT under an undisclosed split), Flash-2P reaches 0.686 ROC-AUC versus 0.589 for 10-rollout Mean LFC and 0.460 for AR Wilcoxon (**Fig. 2a**).

### 4.2 H2: Assay-Conditioned UnifiedAssayDecoder Transfers Across Sequencing Depths

Profiling all 13 pretrained Stage-2 decoders (**Fig. 3**) reveals an 11.0-fold span in baseline expression dispersion (0.250 SciPlex 3 to 2.743 L1000), a 59.5-fold span in mean baseline expression, and a 208-fold span in global perturbation magnitude, which explains why moving an unconditioned decoder onto another platform fails (*R*^2^ ≤ −2.0, **Fig. 3a**). Evaluating UnifiedAssayDecoder (22,982 vs. 34,047 native parameters) across both teacher distillation and real expression data (**Fig. 4, Supplementary Note S3**):

1. **Part A: 13-Domain Teacher Distillation (520 probe profiles; Supplementary Table S3):** Leave-one-dataset-out (LODO) training recovers positive *R*^2^ on 11/13 domains (mean +0.406 vs. −0.181 Naive Cross-Assay, −0.093 Same-Modality, +0.225 Pooled No-Covariates), rescuing SciPlex 3 (+0.877), Tahoe (+0.784), and EmeraldBay (+0.594). Singleton platforms (L1000 −0.962, VCC −1.678) remain difficult scale extrapolations, and while probe-level (*n* = 520) tests favor Unified LODO (*p* = 4.13 × 10^−33^ vs. Naive, *p* = 7.83 × 10^−6^ vs. Pooled No-Cov), domain-mean (*N* = 13) comparisons do not cross 0.05 (*p* = 0.068–0.636).
2. **Part B: Real Held-Out** .**h5ad Transfer (*N* = 240 conditions across 6 datasets; Supplementary Table S4):** On actual held-out perturbation profiles, Unified LODO achieves mean 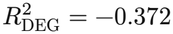 (vs. Native −0.160), outperforming Naive Cross-Assay (-0.705, Δ = +0.333, *q*_BH_ = 1.28 × 10^−4^), Same-Modality Cross (-0.810, Δ = +0.438, *q*_BH_ = 6.52 × 10^−7^), and Pooled No-Covariates (-0.673, Δ = +0.301, *q*_BH_ = 2.18 × 10^−4^). Paired zero-shot inside Flash-2P (*n* = 84 unseen), Unified LPO (leave-platform-out, holding out sister cell lines from the same assay family) preserves transcriptome Pearson Δ (0.268 vs. 0.274 Native; 0.309 vs. 0.277 on RPE1).

### 4.3 H3: Full-Gene Mondrian Conformal Risk Control & De-Confounded Hit Discovery

**Table 2** and **Figure 5** report full-gene ragged conformal interval calibration (*n* = 96 active test conditions) and matched active-vs.-inert hit discovery (*n* = 108 matched A549 + K562 excluding 0-inert RPE1; raw *n* = 128; full stratum breakdown in **Supplementary Note S4, Supplementary Table S5**).

1. **Calibrated Full-Gene Error Bars (Table 2, Fig. 5a):** At 90% nominal coverage, uncalibrated 10-rollout Gaussian intervals cover only **12.50%** of Top-100 true DEGs (width 0.0470), and standard pooled split conformal covers **35.94%** because ~19,000 flat background genes dominate the quantile. Mondrian-Obs restores predicted Top-100 DEG coverage to **98.39%** (66.27% true Top-100, width 0.3088), while Mondrian-CRC satisfies ≥ 1 − *α* true Top-100 DEG coverage across every confidence level (**95.82%** at 90%, 91.59% at 85%, 86.52% at 80%, 53.12% at 50%).
2. **Modality-Divergent Hit Discovery (Fig. 5b, Supplementary Table S5):** In K562 genetic screens (*n* = 44: 28 active vs. 16 real zero-DEG inert), Flash logit concentration achieves **ROC-AUC = 0.7232** and **PR-AUC = 0.8475** (vs. 0.5357 and 0.7197 for 10-rollout Eq. M.15 Z-scores), flagging 3/28 (10.71%) hits at 0.00% FPR and 0.00% empirical FDR at marginal *p* ≤ 0.10. By contrast, across subtle A549 chemical screens (dose-matched SciPlex 3 *n* = 28: Flash 0.1667 vs. AR M=10 0.6667; all A549 chemical *n* = 64: 0.5391 vs. 0.9167), 10-rollout Z-scores outperform single-pass logit divergence, leaving overall matched A549 + K562 (*n* = 108) Eq. M.15 Z at 0.6299 vs. 0.7278 (0.6583 raw Flash KL; 0.5254 raw across all 128 unmatched tests), while 12 inert controls per modality impose Bates’s minimum conformal *p*_min_ = 0.07692 [23] (0.0 BH power at *q* = 0.10).

## 5. Discussion

These experiments establish that CellGemma’s reported failure on broad transcriptome-wide benchmarks (0.493 ROC-AUC) reflects an evaluation and decoding bottleneck rather than an absence of signal inside google/cellgemma-e4b. Because autoregressive rollouts emit only a few hundred tokens and clamp the remaining ~19,000 genes to zero, rank-based tests collapse on massive tie blocks. Reading two uncapped directional forward passes (+ and -) through compacted gene prompts immediately recovers transcriptome-wide ordering (0.651 pure / 0.667 prior-blended ROC-AUC on 84 strictly unseen perturbations; 0.655 / 0.669 across 96 active screens; **Table 1, Fig. 2**) while reducing per-condition latency by 741×–1,400× (0.86–1.63 s vs. 946.87–1,209.38 s). Pairing this single-pass readout with a 23.0K-parameter covariate-conditioned UnifiedAssayDecoder (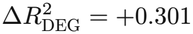 to +0.438 on real .h5ad transfer; **Fig. 4**) and full-gene Mondrian-CRC intervals (raising true Top-100 DEG coverage from 12.50% to 95.82% at 90% nominal target; **Table 2, Fig. 5a**) unifies speed, cross-platform portability, and calibrated uncertainty in one training-free framework.

For experimental laboratories and translational biology teams, these engineering gains translate directly into practical access and decision reliability. Collapsing a 20-minute 10-rollout run into a ~1-second forward pass inside 7.39 GiB VRAM (**Fig. 1**) allows billion-parameter virtual-cell screening on ordinary 8 GB academic workstations rather than multi-GPU clusters. Conditioning Stage-2 decoding on continuous sequencing depth and baseline dispersion (**Fig. 3**) eliminates the need to retrain separate decoder heads whenever a lab profiles a new platform or sequencing depth. For wet-lab follow-up, replacing overconfident Monte Carlo spreads (12.50% true DEG coverage) with finite-sample conformal guarantees provides honest gene-level error bars before committing costly validation assays.

At the same time, exact vocabulary readout separates what decoding fixes from what biological pretraining and benchmark design have not yet solved [7, 26, 27]. Across all 84 unseen zero-shot perturbations, the zero-compute Mean-Shift dataset baseline already attains 0.661 ROC-AUC, 0.389 PR-AUC, and 0.273 Pearson Δ (**Table 1**), and every neural mode retains negative Top-20 DEG *R*^2^ (~ −1.0 to −1.1) and ~0.03 Jaccard overlap among Top-100 DEGs. As shown in formulation audits [7], much of CellGemma’s headline margin on fixed-split benchmarks reflects split-level residual priors, asymmetric shrinkage, and QC pre-filtering, so FlashCellGemma is naturally paired downstream with chromatin accessibility (PolyChrom-Gate) and donor-baseline calibration (EquiCalib [7]). Two-pass marginal extraction omits multi-step gene–gene conditioning beyond position one, which accounts for 10-rollout AR retaining a modest +0.026 Pearson Δ edge (0.300 vs. 0.274, *p* = 9.51 × 10^−4^).

Several operational boundaries guide deployment and future work. First, out-of-domain decoder transfer onto singleton platforms with widely different dynamic ranges (bulk L1000 microarrays [10] or Virtual Cell Challenge assays [15]; **Supplementary Table S3**) still yields negative *R*^2^ without few-shot covariate anchoring, and all local GPU runs executed in 4-bit NF4 precision rather than bfloat16. Second, single-pass logit concentration detects genetic knockdowns reliably in K562 (0.7232 ROC-AUC, 0.8475 PR-AUC) yet loses sensitivity on low-amplitude chemical screens in A549 (SciPlex 3 AUC 0.1667 vs. 0.6667 for 10-rollout AR; **Supplementary Table S5**), where autoregressive rollout dispersion captures subtle dose-dependent responses better than single-pass logits. Finally, holding only 12 matched inert controls per modality caps conformal *p*-values at 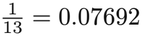 [23], precluding Benjamini–Hochberg discoveries [25] at *q* = 0.10 and showing why future perturbation atlases should routinely embed larger panels of true vehicle and non-targeting negative controls.

## Declarations & Data Availability

### Data Availability

All perturbation screens and pretrained weights analyzed in this study are publicly available from their primary sources: CellGemma weights and Stage-2 decoders at Hugging Face (google/cellgemma-e4b), Tahoe-100M, SciPlex 3, Replogle Perturb-seq, Norman CRISPRa, and the PIE perturbation generalization splits. Processed benchmark tables, split manifests, and UnifiedAssayDecoder checkpoints are archived on Zenodo (Concept DOI https://doi.org/10.5281/zenodo.24902490; v1.0.0 https://doi.org/10.5281/zenodo.24902491).

### Code Availability

The complete FlashCellGemma Python package, single-pass directional logit extractor, UnifiedAssayDecoder, Mondrian conformal calibrators, and figure/table reproduction scripts are openly available under the MIT License at https://github.com/jonugos/flash-cellgemma (preprint DOI https://doi.org/10.64898/2026.12.06.771728; permanent Zenodo archive https://doi.org/10.5281/zenodo.24902490).

### Author Contributions

J.R.G. conceived and designed the study, developed the methodology and open-source software, performed all statistical and computational analyses, generated the figures, and wrote and revised the manuscript.

### Ethics Statement

Not applicable; all analyses use publicly available, de-identified perturbation datasets and open model weights.

## References

[1] Wang, E. et al. Predicting transcriptional responses to diverse perturbations with CellGemma. bioRxiv (2026). 10.64898/2026.12.02.770332

[2] Rizvi, S. A. et al. Scaling Large Language Models for Next-Generation Single-Cell Analysis. bioRxiv (2025). 10.1101/2025.04.14.648850

[3] Theodoris, C. V. et al. Transfer learning enables predictions in network biology. Nature 618, 616–624 (2023). 10.1038/s41586-023-06139-9

[4] Cui, H. et al. scGPT: toward building a foundation model for single-cell multi-omics using generative AI. Nature Methods 21, 1470–1480 (2024). 10.1038/s41592-024-02201-0

[5] Hao, M. et al. Large-scale foundation model on single-cell transcriptomics. Nature Methods 21, 1481–1491 (2024). 10.1038/s41592-024-02305-7

[6] Bunne, C. et al. How to build the virtual cell with artificial intelligence: Priorities and opportunities. Cell 187, 7045–7063 (2024). 10.1016/j.cell.2024.11.015

[7] Rocha-Gomes, J. Benchmark Shortcuts, Literature Bias, and Clinical Confounding in Virtual-Cell Foundation Models. bioRxiv (2026). 10.64898/2026.12.06.771718 (code and benchmark archive: https://doi.org/10.5281/zenodo.24902487)

[8] Zhang, J. et al. Tahoe-100M: A Giga-Scale Single-Cell Perturbation Atlas for Context-Dependent Gene Function and Cellular Modeling. bioRxiv (2025). 10.1101/2025.02.20.639398

[9] Srivatsan, S. R. et al. Massively multiplex chemical transcriptomics at single-cell resolution. Science 367, 45–51 (2020). 10.1126/science.aax6234

[10] Subramanian, A. et al. A Next Generation Connectivity Map: L1000 Platform and the First 1,000,000 Profiles. Cell 171, 1437–1452.e17 (2017). 10.1016/j.cell.2017.10.049

[11] Replogle, J. M. et al. Mapping information-rich genotype-phenotype landscapes with genome-scale Perturb-seq. Cell 185, 2559–2575 (2022). 10.1016/j.cell.2022.05.013

[12] Norman, T. M. et al. Exploring genetic interaction manifolds constructed from rich single-cell phenotypes. Science 365, 786–793 (2019). 10.1126/science.aax4438

[13] Dong, M. et al. Causal identification of single-cell experimental perturbation effects with CINEMA-OT. Nature Methods 20, 1769–1779 (2023). 10.1038/s41592-023-02040-5

[14] Han, Y. et al. TISCH2: expanded datasets and new tools for single-cell transcriptome analyses of the tumor microenvironment. Nucleic Acids Research 51, D1425–D1431 (2023). 10.1093/nar/gkac959

[15] Roohani, Y. H. et al. Virtual Cell Challenge: Toward a Turing test for the virtual cell. Cell 188, 3370–3374 (2025). 10.1016/j.cell.2025.06.008

[16] Vovk, V., Gammerman, A. & Shafer, G. Algorithmic Learning in a Random World. Springer (2005). 10.1007/b106715

[17] Angelopoulos, A. N., Bates, S., Fisch, A., Lei, L. & Schuster, T. Conformal Risk Control. International Conference on Learning Representations (ICLR) (2024). 10.48550/arXiv.2208.02814

[18] Dettmers, T., Pagnoni, A., Holtzman, A. & Zettlemoyer, L. QLoRA: Efficient finetuning of quantized LLMs. Advances in Neural Information Processing Systems (NeurIPS) 36, 10088–10115 (2023). 10.48550/arXiv.2305.14314

[19] Kudo, T. & Richardson, J. SentencePiece: A simple and language independent subword tokenizer and detokenizer for neural text processing. Proceedings of EMNLP: System Demonstrations, 66–71 (2018). 10.18653/v1/D18-2012

[20] Plackett, R. L. The analysis of permutations. Journal of the Royal Statistical Society: Series C (Applied Statistics) 24, 193–202 (1975). 10.2307/2346567

[21] Lotfollahi, M. et al. Predicting cellular responses to complex perturbations in high-throughput screens. Molecular Systems Biology 19, e11517 (2023). 10.15252/msb.202211517

[22] Romano, Y., Patterson, E. & Candès, E. Conformalized quantile regression. Advances in Neural Information Processing Systems (NeurIPS) 32, 3543–3553 (2019). 10.48550/arXiv.1905.03222

[23] Bates, S., Candès, E., Lei, L., Romano, Y. & Sesia, M. Testing for outliers with conformal p-values. The Annals of Statistics 51, 149–178 (2023). 10.1214/22-AOS2244

[24] Verma, R. et al. PIE: Generalizing perturbation effects across unseen perturbations, contexts and datasets. bioRxiv (2026). 10.64898/2026.10.02.756297

[25] Benjamini, Y. & Hochberg, Y. Controlling the false discovery rate: a practical and powerful approach to multiple testing. Journal of the Royal Statistical Society: Series B 57, 289–300 (1995). 10.1111/j.2517-6161.1995.tb02031.x

[26] Ahlmann-Eltze, C., Huber, W. & Anders, S. Deep-learning-based gene perturbation effect prediction does not yet outperform simple linear baselines. Nature Methods 22, 1657–1661 (2025). 10.1038/s41592-025-02772-6

[27] Kedzierska, K. Z., Crawford, L., Amini, A. P. & Lu, A. X. Zero-shot evaluation reveals limitations of single-cell foundation models. Genome Biology 26, 101 (2025). 10.1186/s13059-025-03574-x

